# idFISH for high-definition cell and RNA mapping in thick intact tissue

**DOI:** 10.64898/2026.12.08.772361

**Authors:** Jialin Liu, Ching-Po Yang, Hui-Min Chen, Romie Angelo Azur, Christabel Tan, Shu Zhou, Jui-Chun Kao, Junzhi Sun, Tomer Stern, Tzumin Lee

## Abstract

Development unfolds through dynamic changes in gene expression, yet current single-cell and spatial transcriptomic technologies often describe static cell states without the spatial and lineage relationships needed for understanding how those states arise. Here we re-imagine iterative deep FISH (idFISH) to track development from fixed samples. We increased FISH throughput without compromising quality. We created a 3D image processing pipeline to map packed cells and RNAs with precision in deep tissues. We exemplified the power of idFISH in tracking fly and mouse brains, generating spatially resolved expression matrices at single-cell resolution that support comparisons across specimens. By making developmental states measurable in their native spatial and lineage context, idFISH realizes studying development in fixed tissues as a quantitative dynamical system.

---

Brain development emerges from changes in gene expression that occur in cells with defined positions, neighbors and lineage histories. Single-cell RNA sequencing resolves molecular states at scale, but dissociation removes cells from their native three-dimensional organization. Barcoding- and thin-section spatial transcriptomic methods, including Visium, Xenium, MERFISH, seqFISH+ and osmFISH, can retain two-dimensional spatial context in tissue sections [1–5]. However, intact developing tissue remains a difficult measurement environment. Informative cells may lie deep in the specimen, cell bodies can be densely packed, and the specimen and resulting images must remain interpretable across repeated cycles of chemistry and imaging. A developmental measurement is therefore useful only when each expression profile can be traced to a cell, a position and the image evidence from which it was derived.

Several technologies address complementary parts of this problem. Expansion microscopy improves optical access and effective resolution in thick specimens [6,7]. Expansion-Assisted Iterative Fluorescence In Situ Hybridization (EASI-FISH) combines biomolecule anchoring, tissue homogenization and expansion with repeated amplified RNA detection in thick tissue [8,9]. Third-generation hybridization chain reaction (HCR v3) provides split-initiator probes and hairpin amplification for sensitive target detection [10]. Together, these methods establish the experimental basis for deep-tissue RNA imaging, but they do not by themselves convert repeated volumetric acquisitions into a traceable cell-by-gene matrix.

Four linked measurement problems remain. First, expansion, stripping and reprobing must preserve detectable RNA signals throughout tissue depth and across imaging cycles. Second, global displacement and local deformation must be corrected before puncta from different cycles can share one coordinate system. Third, RNA puncta must be distinguished from background across gene-, channel- and depth-dependent image conditions. Fourth, cell masks must be reconstructed accurately despite dense packing, orientation-dependent boundaries and segmentation errors, so that transcripts can be assigned to individual cells. Failure at any stage propagates to the final matrix, requiring assay performance, molecular reconstruction and cell assignment to be evaluated as a connected measurement chain.

To solve these challenges, we present idFISH, an integrated platform that couples an EASI-FISH-derived assay to coordinated image reconstruction, puncta detection, three-dimensional segmentation and expert review. We evaluate the complete workflow in lineage-labeled cells of the densely packed 24-hour-after-puparium-formation (24h APF) *Drosophila* lateral antennal lobe (lAL) lineage and a thick slice through the motor cortex of a postnatal day 62 mouse. The output is a Cellxgene-ready AnnData object [11,12] that links cell-resolved RNA counts to spatial, mask and provenance metadata. This study tests whether idFISH can produce reproducible deep-tissue expression maps; reconstruction of developmental trajectories lies beyond its present scope.

## RESULTS

### Iterative HCR supports RNA detection through deep intact tissue

Here we present idFISH (Fig. 1), an HCR-based protocol that quantifies RNA molecules and visualizes proteins in expanded tissue, round after round, in deep whole-mount tissue and thick sections. It extends the chemistry of HCR and the expansion of EASI-FISH, and three changes let dozens of genes be read from one thick sample: the sample is bonded into the chamber where it is imaged, proteins are recorded in the gel with oligonucleotides before expansion, and each round ends with a wash that removes probes but keeps anchored DNAs and RNAs.

**Figure 1.**
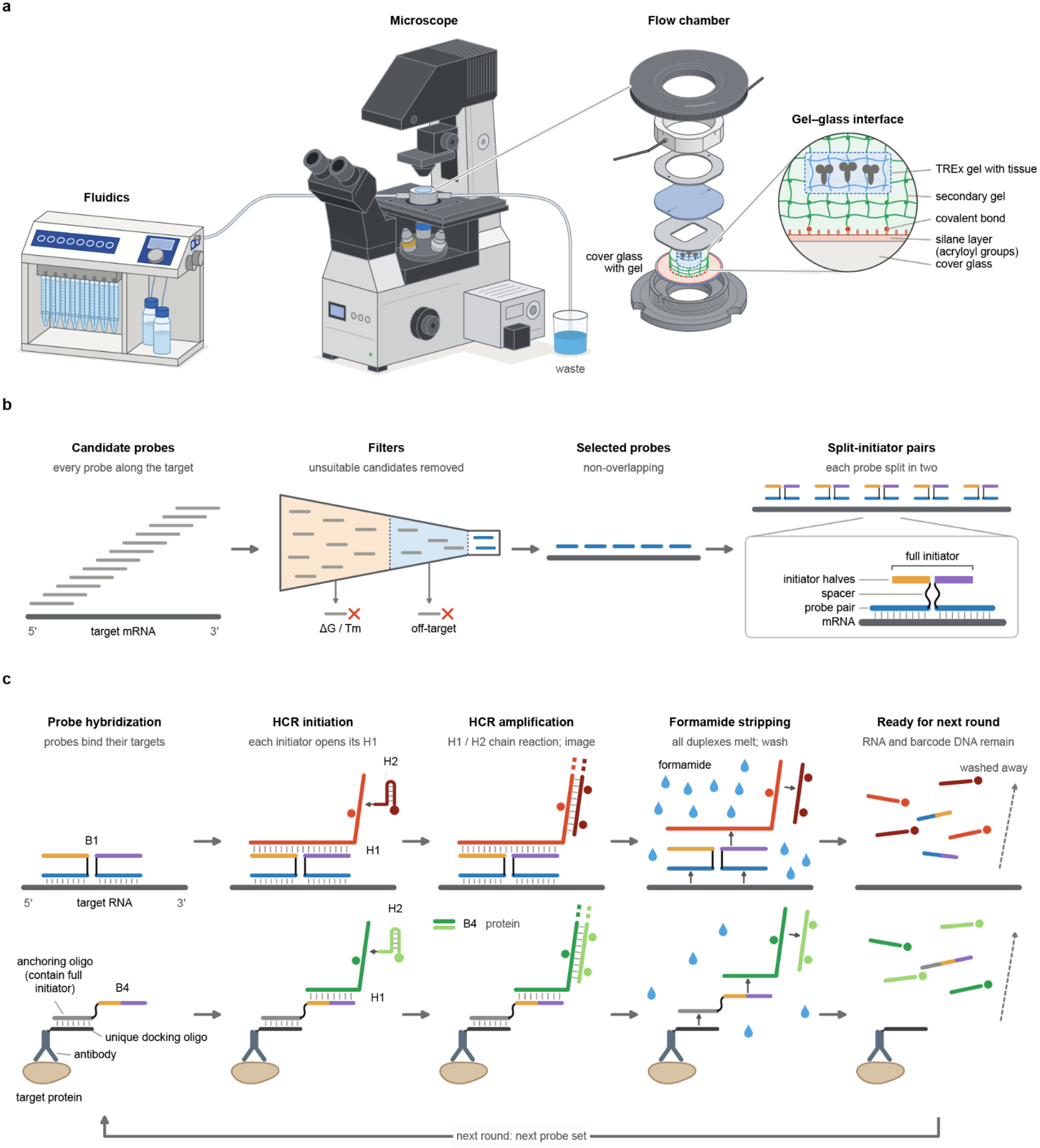
Sample mounting, probe design and workflow of idFISH. All panels are schematics. **a**, Overview of setup. An automated fluidics unit to deliver the reagents programmably to the flow chamber on a temperature controlled motorized stage of an inverted spinning disk confocal microscope. The exploded view of the flow chamber assembly with the coverslip that carries the gel. Schematic of the expansion gel (TREx) with the tissue lies in a secondary gel, which is covalently bonded (red dots) to the acryloyl groups of a silane layer on the coverslip. **b**, Probe design. All possible probes along the target mRNA are generated. Candidates with an unfavorable ΔG or melting temperature (Tm) are removed, followed by BLAST to remove off-target candidates. Non-overlapping probes distributed along the target are selected and split into two probes that carry a flexible spacer and one half of an HCR initiator (HCR v3 split-initiator probe pairs). **c**, Schematic of the experimental workflow, for an RNA target (top) and a protein target (bottom). Probe hybridization: the probe pairs bind to target RNAs; the protein is bound by an antibody that carries a unique docking oligo, to which an anchoring oligo containing the full initiator is hybridized. HCR initiation: each initiator opens its hairpin H1 (dots, fluorophores). HCR amplification: H1 and H2 add in a chain reaction and form a fluorescent polymer, and the sample is imaged. Formamide stripping: formamide melts all duplexes, and the released strands are washed away. The RNAs and the anchoring oligo on the antibody remain for the next round, which starts with the next probe set.

To automate the rounds, we bonded the sample into the chamber where it is imaged. After expansion, the tissue-containing hydrogel is re-embedded on a silanized cover glass, which covalently binds the secondary polyacrylamide gel to the glass, and that cover glass is assembled into the flow chamber on the stage of the microscope (Fig. 1a). A commercial fluidic system, the Aria, then runs every step of a round including probe hybridization, HCR amplification, DAPI staining and stripping, with the two HCR hairpins held apart and mixed only as they are injected. Therefore, a round needs neither custom hardware nor any handling of the sample.

To detect RNA and protein in the same sample, we use the same HCR amplification for both. mRNAs are detected with HCR v3.0 split probes, commercial (Molecular Instruments) or designed in house. It takes two primary probes, each carrying one half of an HCR initiator, to trigger HCR when they are hybridized to the target next to each other (Fig. 1b). Proteins are labeled with oligonucleotides before expansion. The protein is bound by an antibody conjugated to a short DNA barcode (oYo-Link), and the barcode is hybridized to a strand that carries a full HCR initiator and a 5′ acrylate, which is polymerized into the expansion hydrogel (Fig. 1c). The initiator stays in place through digestion and expansion, and the protein proxy is then amplified and imaged like an RNA in any round.

To keep the DNA in the sample intact from round to round, we remove the probes with formamide instead of DNase. Each round ends with a high-stringency wash in 75% formamide (Fig. 1c), in place of the DNase treatment of EASI-FISH. Our probes are specifically designed to be removed by this wash. This preserves two kinds of DNA: the anchored initiator of the protein label and the genomic DNA. The latter is re-stained with DAPI in every round and provides landmarks for registration between rounds.

### Multi-step registration and automated spot detection enable accurate RNA localization across iterative imaging cycles

In idFISH, each gene is detected in one of several iterative imaging cycles, so the transcripts of a cell can be counted only after all cycles have been brought into a common frame. Although the sample remains on the microscope stage throughout the cycles, repeated probe stripping and re-hybridization can introduce both global shifts and nonlinear local deformations at the micrometer-level (Fig. 2a). These changes are difficult to correct robustly with a single registration method. We therefore developed a multi-step registration strategy, which includes correcting the shift and rotation (coarse), the scaling and shear (affine) and the remaining local deformation (local) in turn (Fig. 2b). To maximize registration quality, we typically use the first imaging cycle whose nuclei (DAPI) and GFP are acquired with longer exposure time as the fixed reference cycle, and register all subsequent moving cycles to this reference.

**Figure 2.**
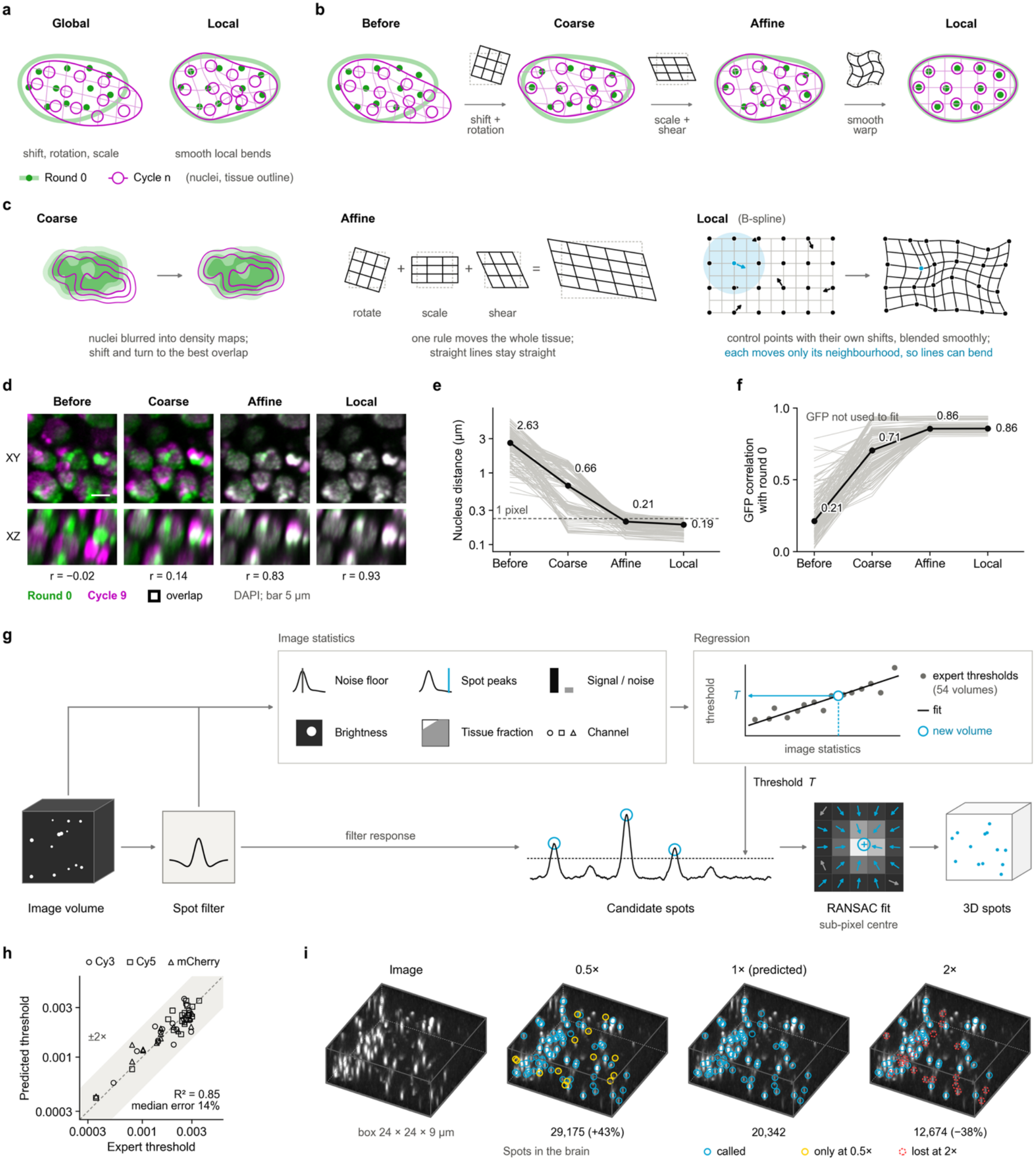
Multi-step registration and automated spot detection. **a**, Distortions between imaging cycles (schematic): global shift, rotation and scaling, and smooth local bends. Green, round 0 (tissue outline and nucleus centers); magenta, a later cycle. **b**, The three registration steps and the result expected after each. **c**, How each step works. Coarse: nucleus centers are blurred into density maps, and the later map is rotated and shifted to the best overlap. Affine: one linear transformation is fitted to the nucleus centers by coherent point drift. Local: a cubic B-spline whose control points (40 × 40 × 20 µm apart) each move only the tissue around them. **d**, DAPI of round 0 (green) and cycle 9 (magenta) at each stage, in the 24-µm window where the local step moved nuclei the most (0.66 µm); white, overlap; r, correlation of the high-pass-filtered volumes. Scale bar, 5 µm. **e**, Median distance between matched nucleus centers. Gray, brain–cycle pairs (n = 144; 16 brains × 9 cycles); black, median; dashed line, one XY pixel (0.23 µm). **f**, Correlation of high-pass-filtered GFP with round 0 (n = 144); GFP was not used for the registration. **g**, Spot detection (schematic). Six statistics of the volume and its spot-filter response (noise floor, spot peaks, signal-to-noise ratio, brightness, tissue fraction and channel) are used by a regression model trained on expert thresholds to predict the threshold *T*; candidate spots above *T* are localized by radial-symmetry fitting with RANSAC (RS-FISH). The regression plot is a drawing, not data. **h**, Predicted against expert thresholds, each of three brains of an independent dataset predicted by a model fitted to the other two (n = 54 volumes). Dashed line, equality; gray band, within two-fold. **i**, Spot calls at 0.5×, 1× and 2× the predicted threshold in a 24 × 24 × 9 µm box of one *mid* volume. Blue, called; yellow, called only at 0.5×; red dashed, lost at 2×; numbers, spots in the whole brain. Data in d–f and i are from 24 h APF *Drosophila* brains.

We first establish global correspondence in the coarse step. The nucleus centers of each cycle are converted into a density map, and the map of the later cycle is rotated and shifted to the position at which it best overlaps that of round 0 (Fig. 2c, Coarse). Next in the affine step, a single linear transformation combining rotation, scaling and shear is fitted to the nucleus centers by coherent point drift [13] (Fig. 2c, Affine). To establish local corrections at sub-pixel level, nuclei are matched between the two rounds, and their residual displacements are fitted with a cubic B-spline [14], a smooth deformation defined by control points on a regular grid, each of which moves only the tissue around it (Fig. 2c, Local).

We assessed the accuracy of the registration in 16 brains, each imaged in nine cycles. The median distance between matched nuclei decreased to 0.21 µm after the affine step and to 0.19 µm after the local step, both below the size of one pixel (Fig. 2e). Compared to the affine step, the local step mattered most where the gel had deformed locally. In the region with the largest such deformation, it corrected a shift of up to 0.66 µm that the affine step had left (Fig. 2d). It has also improved the residual error consistently in 142 out of 144 registrations. As another independent test, we used the GFP channel, which is imaged in every cycle but is not used for registration. The correlation between the GFP image of each cycle and the first cycle increased from 0.21 before registration to 0.86 after it (Fig. 2f). Thus, every imaging cycle is aligned to the reference with sub-pixel accuracy.

The next challenge is to automatically recover the spatial location of each RNA molecule. RNA fluorescence signals vary widely, making fixed spot-detection parameters unreliable across genes and imaging cycles. We therefore employed RS-FISH [15] for punctum localization and automated the parameter tuning that would otherwise require extensive manual adjustment of parameters. One key parameter is the intensity threshold separating candidate RNA puncta from background fluctuations. To determine this threshold automatically, experts first hand-tuned thresholds for 200 representative RNA volumes spanning different fluorescence channels and robust class-marker genes. We then used these thresholds to train an elastic-net regression model. For each volume, the model predicts its threshold by elastic-net regression [16] from six statistics of the image: the noise floor, peak amplitude and signal-to-noise ratio of the filter response, the image brightness, the fraction of the volume occupied by tissue, and the imaging channel (Fig. 2g). Gene-specific spot-scale parameters are supplied separately.

When the volumes of each training brain were predicted by a model fitted to the other brains, the predicted thresholds agreed decently with the manual ones with a R² of 0.85 (Fig. 2h). To examine how the threshold affects the result, we repeated the detection at half and at twice the predicted value, which changed the number of spots by +43% and −38%, respectively (Fig. 2i). We also developed a quality-control module (iViewer) that jointly visualizes registered images and puncta location in both 2D and 3D. Such visual inspection of the calls in three dimensions indicated that the predicted threshold captured the visible spots, whereas the lower threshold added calls where no clear spot was present and the higher one missed dim but visible spots (Fig. 2i). Thus, automatic thresholds allow all volumes of an experiment to be processed without manual tuning, with values close to those chosen by an expert.

### Tissue-specific fine-tuning and rotation consensus enable accurate three-dimensional cell segmentation in densely-packed fly brain

Assigning registered RNA puncta to individual cells requires accurate three-dimensional (3D) instance masks at voxel resolution. This is particularly challenging in the *Drosophila* brain, where neuronal cell bodies are tightly packed and frequently touch or overlap with each other. To address the challenge, the GFP-marked membranes of the cells in the lAL clone, besides DAPI, are imaged in each round. However, general-purpose segmentation models do not take multiple channels as input to improve cell segmention (Fig. 3a). Even for human experts, tracing ambiguous boundaries consistently through an entire volume is challenging, making manual segmentation impractical at the scale of idFISH datasets. We therefore developed iSegmenter, which has two parts: the iSegmenter model, a Cellpose-SAM [17] model fine-tuned to segment densely packed cells along both nucleus and optional membrane boundaries, and a rotation-consensus procedure modified from test-time augmentation (TTA [18]) that corrects errors in the model’s predictions.

**Figure 3.**
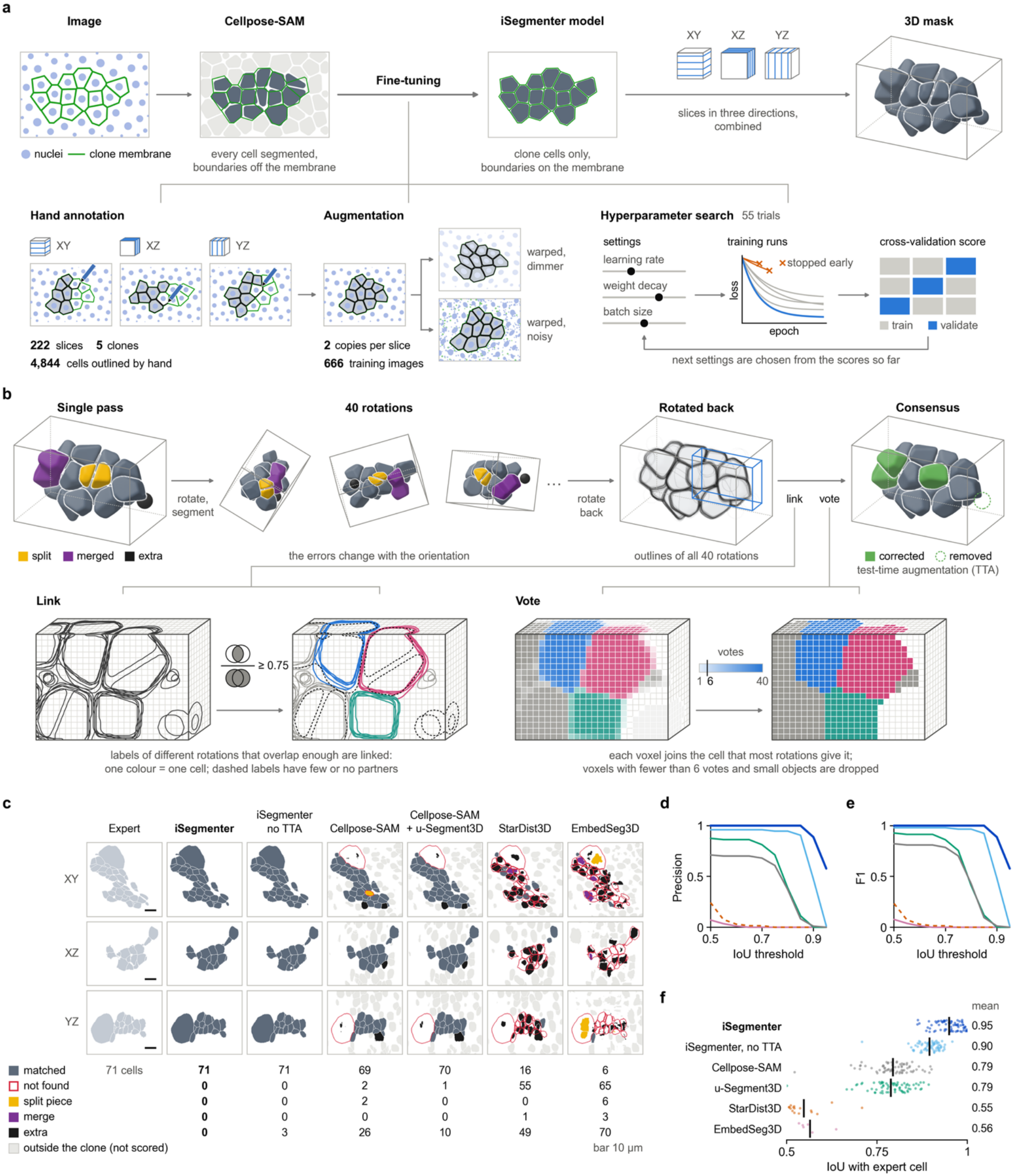
Fine-tuning and rotation consensus give accurate 3D masks of densely packed cells in the fly brain. **a**, The iSegmenter model (schematic). Cellpose-SAM segments every cell, with boundaries off the membranes of the labeled clone; the fine-tuned iSegmenter model segments the clone cells along their membranes. Fine-tuning used hand annotation (222 slices in three orientations from five clones; 4,844 cells), augmentation (two warped copies of each slice with altered brightness, contrast, channel balance, noise or blur) and a hyperparameter search (55 trials with Optuna, scored by three-fold cross-validation). Predictions on slices in three orientations are combined into one 3D mask. **b**, Rotation consensus (test-time augmentation, TTA), on a 3D toy clone. A single pass may split a cell (yellow), merge two cells (purple) or call an extra object (black). The volume is segmented in 40 random orientations, and each mask is rotated back. Labels are linked across rotations at an intersection over union (IoU) of at least 0.75 (Link), each voxel joins the cell that most rotations give it, and voxels with fewer than 6 votes are removed (Vote). The consensus corrects the errors (green) and removes the extra object (dashed outline). **c–f**, Comparison with an expert’s 3D mask of a clone not used for training (71 cells; 60 h after larval hatching). **c**, XY, XZ and YZ planes of each mask. Dark gray, matched one-to-one to an expert cell at IoU ≥ 0.5; red outline, expert cell not found; yellow, split piece; purple, merge; black, extra object; light gray, outside the clone (not scored). Numbers, counts over the whole volume. iSegmenter, no TTA: one pass in the original orientation. StarDist3D and EmbedSeg3D: published weights, nuclear channel, image resized to the nucleus size of their training data. Scale bars, 10 µm. **d**, Precision against the IoU required for a match. **e**, F1 score against the IoU required for a match. In d and e, the StarDist3D line is dashed. **f**, IoU of each matched cell with its expert cell; line and number, mean.

The fine-tuning process rests on three components. Because Cellpose-SAM predicts masks in two dimensions, the model is fine-tuned on 2D masks only. To train the model to segment only cells with both DAPI and cell boundary signals, experts outlined by hand every clone cell in 222 image slices taken from five clones in three orthogonal directions (XY, XZ and YZ), 4,844 distinct cells in total (Fig. 3a, Hand annotation). To make the model robust to variation in cell shape and image quality, two altered copies of each annotated slice are added to the training set: the image and its outlines are warped together, and the brightness, contrast, noise or sharpness of the image is changed (Fig. 3a, Augmentation). To make the best use of these annotations, the training settings are optimized by an automated hyperparameter search (Optuna [19]), in which each candidate setting is scored by cross-validation and the scores guide the choice of the next (Fig. 3a, Hyperparameter search). To segment a new volume, the iSegmenter model is applied to its slices in the same three directions, and the resulting 2D predictions are assembled into a single 3D mask, as in Cellpose [20] (Fig. 3a, 3D mask).

A single pass of the iSegmenter model still leaves errors. For example, a cell may be split in two (over-segmentation), two neighboring cells may be merged into one (under-segmentation), an absent object where there should be a cell (false negative), or an extra object where there is no cell (false positive) (Fig. 3b, Single pass). We reasoned that such errors depend on the orientation in which the volume is presented to the model, whereas a correctly segmented cell should be found in every orientation. We therefore developed a rotation-consensus procedure, an extension of TTA [18] as the second part of iSegmenter. The original TTA was introduced in two dimensions with six exact transforms: the original image, horizontal and vertical flips, and 90°, 180° and 270° rotations. We instead rotate the volume by arbitrary angles in three dimensions so each cell enters the model in a new pose rather than a rearrangement of the same voxels. For matching cells across orientations, the original TTA matches objects sequentially by iteratively pairing each with its best match, filtered by an IoU (Intersection over Union) threshold. Instead, we compute the IoU for every pair of objects across every pair of orientations simultaneously, so no orientation serves as the sole reference. Next, each connected group of linked objects (IoU ≥ 0.75) becomes one candidate cell (Fig. 3b, Link). Additionally, the original TTA keeps an object at the mask level only when a majority of the transforms contain it and averages the matched masks. Our vote is at the voxel level. A voxel is assigned to one candidate cell with the most votes and kept only if at least 6 orientations agree. The final consensus mask retains the cells reproduced across orientations (Fig. 3b, Consensus).

We evaluated iSegmenter on a clone in which an expert had annotated every cell in 3D (71 cells), and compared it with four existing methods: Cellpose-SAM, Cellpose-SAM combined with u-Segment3D [21], StarDist3D [22] and EmbedSeg3D [23] (Fig. 3c). A segmented object was scored as correct if it paired one-to-one with an expert cell at an IoU of at least 0.5. Compared with general-purpose methods, iSegmenter recovered all 71 cells (recall, 1.00) with a precision of 1.00, whereas Cellpose-SAM, alone or combined with u-Segment3D, reached a precision of 0.71–0.88 (Fig. 3c,d). iSegmenter’s cell boundaries also agreed more closely with the reference. The mean IoU of matched cells was 0.95, against 0.79 for the two Cellpose-SAM-based methods (Fig. 3f), and its F1 score (harmonic mean of the precision and recall) remained high as the IoU required for a match was raised (Fig. 3e). StarDist3D and EmbedSeg3D, applied with their published weights, recovered less than a quarter of the cells (Fig. 3c). Compared to a single pass of the iSegmenter model without TTA, the full iSegmenter workflow removed the extra objects and improved the cell boundaries (mean IoU, 0.95 against 0.90), while recall was maintained (Fig. 3c,d,f). Thus, fine-tuning on expert annotations and rotation consensus together provide 3D masks of individual cells in the fly brain more accurately than general-purpose methods.

### idFISH yields reproducible and sensitive single-cell measurements in the pupal *Drosophila* brain

We first evaluated idFISH in the *Drosophila* central brain at 24 hours after puparium formation (APF). At this stage, the postmitotic neurons derived from a single neuroblast have acquired distinct class and subclass identities, which are reflected both in their transcription-factor expression and in the spatial arrangement of their cell bodies, and have begun to differentiate from their closely related siblings [24–27]. Resolving these identities requires quantifying transcription-factor transcripts in individual, densely packed cells, and therefore provides a stringent test of the sensitivity and stability of the platform. We imaged 27 genes, including class-specific transcription factors, temporal factors and neurotransmitter markers, in whole-mount brains carrying labelled lAL neuroblast clones, and analyzed five clones from four brains, comprising 1,255 segmented cells (Fig. 4a). To assign cell identities, we performed hierarchical clustering on the cells of all clones combined, using the class-marker and neurotransmitter genes, and manually annotated the class identity of each cluster on the basis of its marker expression. This assigned 93% of the cells to the three major classes of the lineage: AMMC neurons (mid, acj6, Lim3), lateral projection neurons (lPNs; unpg, vvl, otp, mirr) and local interneurons (LNs; D, Dr, Ets65A). Although spatial information was not used for annotation, neurons of the same class were spatially clustered within each clone (Supplementary Fig. 1). This was most obvious for AMMC neurons. LNs were also enriched among their own neighbours, whereas lPNs were more intermingled with the other classes.

**Figure 4.**
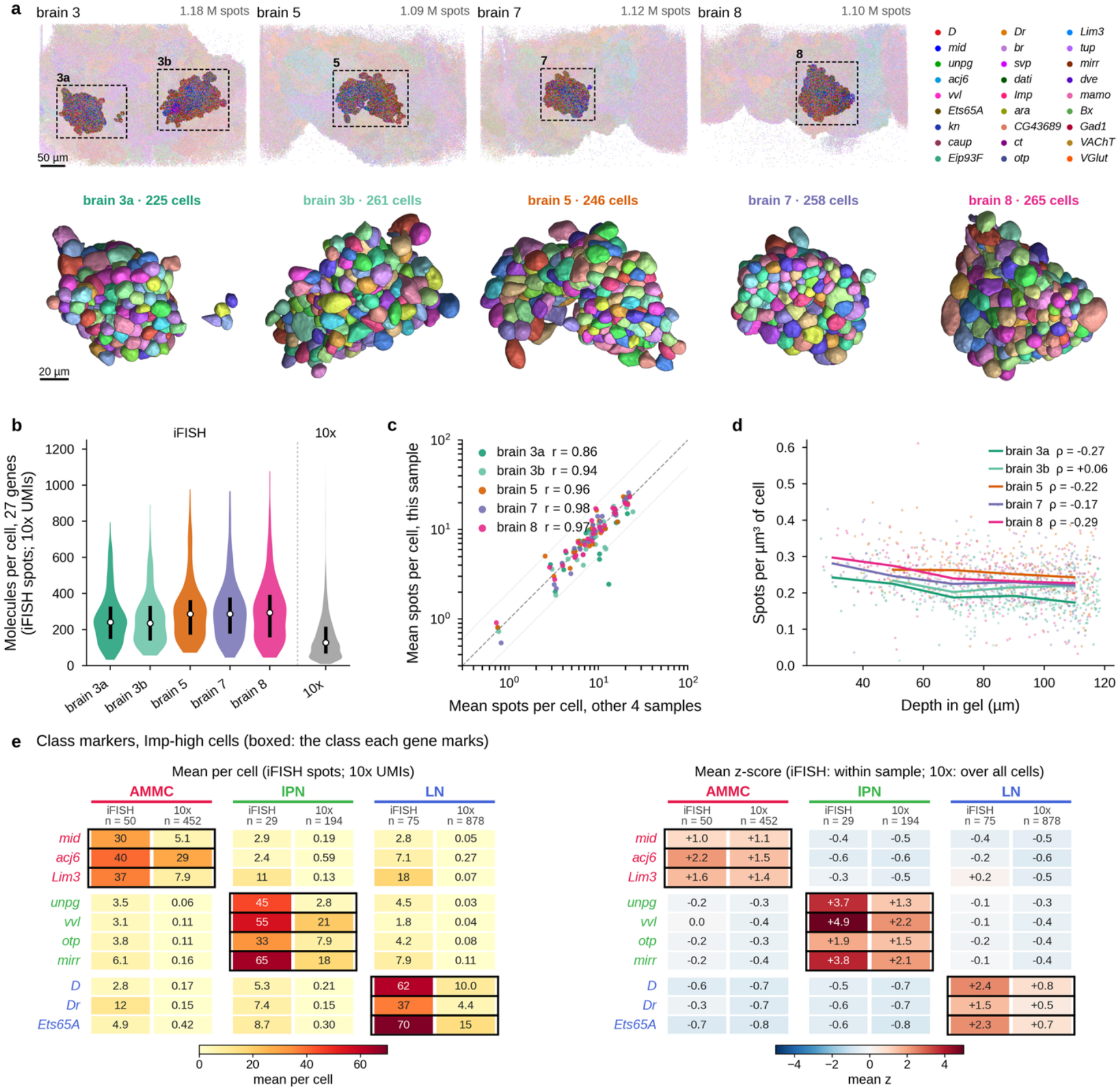
idFISH gives reproducible and sensitive single-cell measurements in the 24 h APF *Drosophila* brain. **a**, Top, registered spots of all 27 genes in four brains (one color per gene; 1.09–1.18 million spots per brain); dashed boxes, the five lAL clones analyzed (two in brain 3). Bottom, 3D masks of the cells of each clone (225–265 cells per clone). Scale bars, 50 µm (top) and 20 µm (bottom). **b**, Molecules of the 27 genes per cell in the AMMC neurons, lPNs and LNs of each clone (idFISH spots) and in cells of the same classes in scRNA-seq (10x Genomics; unique molecular identifiers). White dot, median; black bar, interquartile range. **c**, Mean spots per cell of each gene in one clone against the mean of the other four clones. Dashed line, equality; dotted lines, two-fold; r, Pearson correlation of log10 means. **d**, Spot density (spots per µm³ of cell volume) against depth in the gel. Dots, cells; lines, medians in 20-µm bins; ρ, Spearman correlation. **e**, Class markers in *Imp*-high (early-born) neurons of each class: mean count per cell (left) and mean z-score (right) in idFISH and scRNA-seq. idFISH z-scores are computed within each clone, and scRNA-seq z-scores over all sequenced cells. Boxes, the class each gene marks; n, cells per class and platform. Distances and volumes are in expanded-gel units.

We next asked whether idFISH measurements are consistent across samples. The total number of transcripts detected per cell for the 27 genes was similar in all five clones, with medians of 236–294 spots per cell (Fig. 4b). Spot density per unit cell volume was likewise comparable between clones and showed little dependence on imaging depth over the approximately 100 µm imaged (Fig. 4d), indicating that detection efficiency is maintained deep in the gel. At the level of individual genes, mean expression per cell was highly correlated between each clone and the remaining four, despite a 30-fold range span across the panel (Fig. 4c and Supplementary Fig. 2a). Finally, class composition was nearly identical across clones, with AMMC neurons and lPNs accounting for approximately half of the LNs respectively. Together, these results show that idFISH provides quantitatively reproducible measurements of both transcript abundance and cell-class composition across brains.

To benchmark the sensitivity of idFISH, we generated single-cell RNA-sequencing (scRNA-seq; 10x Genomics) data from brains at the same stage (with ∼100-fold coverage) and compared the same 27 genes in cells of the same three classes. idFISH detected approximately two-fold more molecules per cell than scRNA-seq (Fig. 4b). Ten class markers were also detected at a median 4.4-fold higher level in their respective classes (Supplementary Fig. 2b). Additionally, we compared the specificity of marker expression on the two platforms using z-scores computed for each gene within each sample (Methods). All class markers were enriched in their own class and depleted from the other two at a comparable level on both platforms (Supplementary Fig. 2b). We further restricted the comparison to early-born neurons that have the strongest class marker expression, identified by high expression of the temporal factor *Imp* (Method). In this population, on-class marker enrichment was higher in idFISH than in scRNA-seq for nine of the ten markers (Fig. 4e). Therefore, idFISH achieves higher detection sensitivity than droplet-based scRNA-seq while discriminating cell classes comparably overall and better in early-born neurons, and it additionally preserves the three-dimensional position of each cell.

### idFISH resolves cortical cell types in thick sections of the adult mouse brain

We next asked whether idFISH extends to mammalian tissue. We imaged the central 32 µm of a 100-µm-thick slice through the motor cortex of a postnatal day 62 mouse, covering 0.70 × 1.57 mm and spanning all cortical layers (Fig. 5a), and detected 24 genes in six rounds: markers of the glutamatergic subclasses of each cortical layer, together with the glutamatergic marker Sv2b and the GABAergic marker Gad1. Imaging at this depth illustrates that idFISH can image deep within thick mammalian samples. For data preprocessing, we applied the same cross-cycle registration and puncta location detection steps (Methods). We also segmented the cells in 3D with iSegmenter and compared its masks with 117 cells annotated by an expert in one block of the section. Although its model had been fine-tuned only on *Drosophila* brain images, iSegmenter still recovered 93% of the cells with outlines almost identical to the expert’s (median IoU, 0.99), an accuracy similar to that obtained in the fly brain, and outperformed competing methods (Fig. 5d–f). To assign cell identities, we integrated the 5,623 cells imaged in all six rounds with a single-nucleus RNA-sequencing (snRNA-seq) reference of the mouse primary motor cortex [28,29] using Harmony [30], and transferred class and subclass labels by a nearest-neighbor vote on the 24 genes. This classified 73% of the cells as glutamatergic, and divided these into eight subclasses, from L2/3 IT to L6b (Fig. 5b,c). Although the labels were assigned from expression alone, each subclass occupied its expected laminar position (Fig. 5g), and the order of the subclasses by cortical depth agreed with that in MERFISH data from the same region [31] (Spearman’s ρ = 0.98).

**Figure 5.**
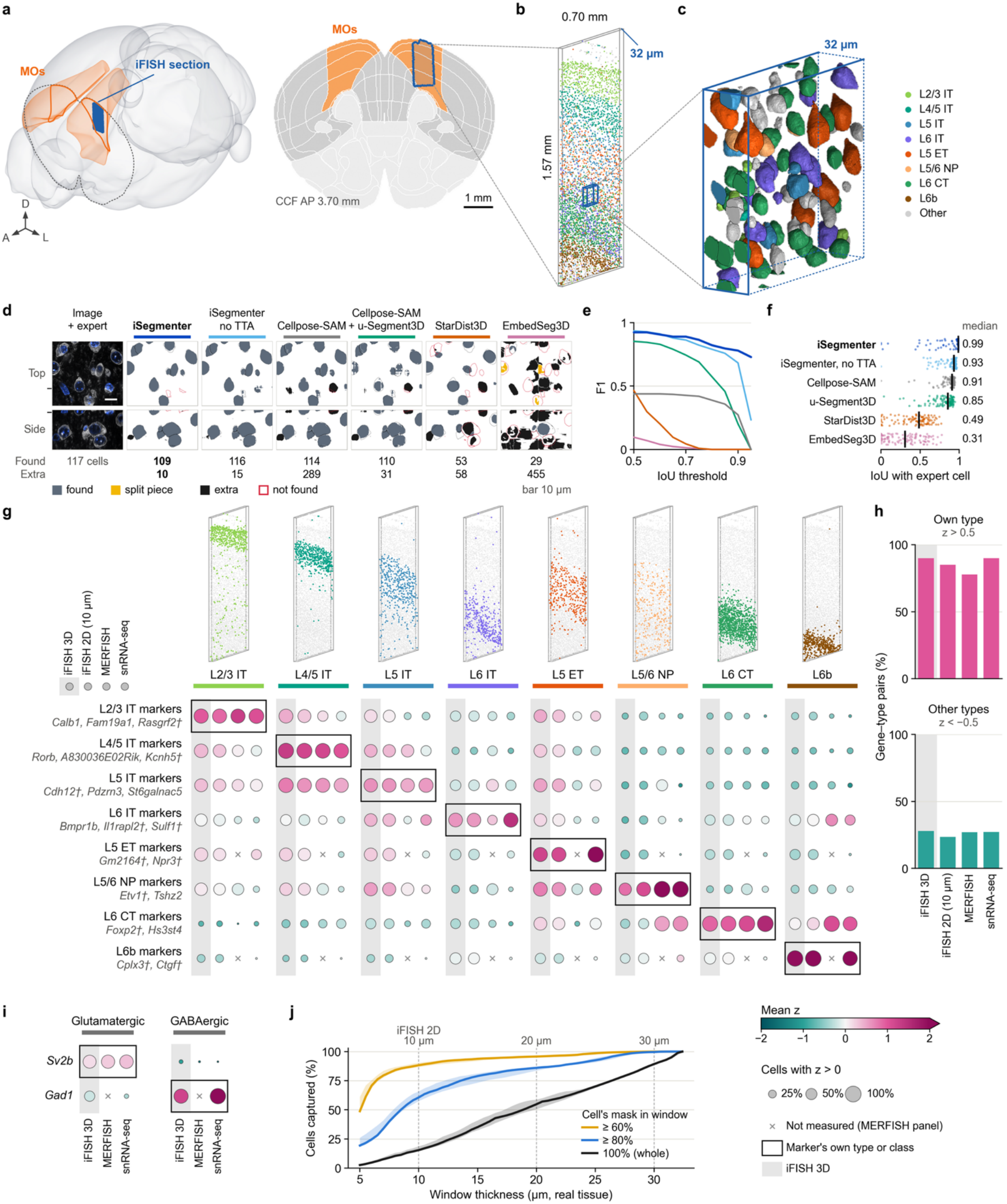
idFISH resolves cortical cell types in a 32-µm section of the adult mouse brain. **a**, Position of the section (blue) in the Allen Common Coordinate Framework, with the secondary motor cortex (orange); right, the coronal plane at AP 3.70 mm. Scale bar, 1 mm. **b**, Centroids of the 5,623 cells imaged in all six rounds, colored by the glutamatergic subclass transferred from snRNA-seq; other, GABAergic and non-neuronal cells. Box, 0.70 × 1.57 mm × 32 µm of tissue. **c**, 3D cell masks in the 120-µm cube marked in b. **d–f**, Segmentation compared with an expert’s 3D masks of the 117 cells in a block through the full depth of the section (194 × 59 × 32 µm). Methods as in Fig. 3c. **d**, A 58 × 53 µm window in top view (one plane) and side view (one row through the full depth): the image (28S rRNA, gray; DAPI, blue; expert outlines, white) and the objects of each method, colored by outcome as in Fig. 3c. Numbers, cells found at IoU ≥ 0.5 and extra objects in the whole block. Scale bar, 10 µm. **e**, F1 score against the IoU required for a match. **f**, IoU of each expert cell with its best-fitting object (0 if none); line and number, median. **g**, Top, the box of b once per subclass. Bottom, layer markers (rows) in each subclass (column groups) for idFISH 3D, idFISH 2D (three 10-µm slabs), MERFISH and snRNA-seq. Color, mean z-score of the row’s markers; size, percentage of cells with z > 0; black boxes, each subclass’s own markers; †, gene not on the MERFISH panel; ×, none of the row’s markers measured by MERFISH. **h**, Percentage of gene–subclass pairs with z > 0.5 in the gene’s own subclass (top) and z < −0.5 in the others (bottom), one gene at a time. **i**, *Sv2b* and *Gad1* in glutamatergic and GABAergic cells, as in g. **j**, Percentage of cells, centered in a window of the given thickness, that keep at least 60% (gold), 80% (blue) or all (black) of their mask in the window; median (line) and interquartile range (band) over 200 positions; the 4,195 cells whose masks are whole in depth. In g–i, idFISH cells lie within 1.46 mm of the pia and have volumes of 100–3,000 µm³; MERFISH, Allen Brain Cell Atlas; snRNA-seq, primary motor cortex.

To assess the specificity of these measurements, we compared the expression of the layer markers across subclasses in idFISH, MERFISH [3,31] and snRNA-seq, using z-scores computed for each gene within each dataset. In idFISH, the markers of every subclass were enriched in their own subclass (mean z-score, 0.6–2.0; Fig. 5g). This also held for the individual genes (Supplementary Fig. 3a): 18 of the 20 markers were enriched in their own subclass (z > 0.5), the same number as in snRNA-seq and slightly higher than MERFISH (Fig. 5h). By contrast, only about a quarter of the marker–subclass pairs showed depletion from the other subclasses on any of the three platforms (Fig. 5h). This is expected, because these markers are not expressed in an on/off manner, and cortical subclasses are often distinguished by the combined expression of several markers [32]. We repeated the comparison with a relaxed and a strict threshold (Supplementary Fig. 3b). With a relaxed threshold (z > 0), every marker was enriched in its own subclass on all platforms, although depletion from the other subclasses was somewhat less frequent in idFISH. With a strict threshold (z > 1), idFISH performed slightly below, but remained comparable to, the other platforms. These results were maintained when the idFISH section was divided computationally into 10-µm slabs to match the thickness of the MERFISH sections (Fig. 5g,h and Supplementary Fig. 3). Likewise, Sv2b and Gad1 marked glutamatergic and GABAergic cells, respectively, with contrast comparable to that of the reference datasets (Fig. 5i). Thus, idFISH resolves cortical cell types with a marker specificity on par with established spatial and sequencing methods.

Finally, we asked what is gained by imaging a thick section in three dimensions. Because every cell is segmented in 3D (Fig. 5c), we could determine which cells are contained intact: three quarters of the cells lay entirely within the 32-µm section. To estimate how many of these a thinner section would capture, we placed windows of 5–32 µm within the section and counted the cells whose entire volume fell inside them. A 10-µm window, the thickness typically used for spatial transcriptomics, contained only 15% of them whole, compared with 55% at 20 µm and 89% at 30 µm (Fig. 5j). Thick-section idFISH therefore measures predominantly intact cells, whereas thin sections sample mostly cell fragments. Together with the results in *Drosophila*, these data show that idFISH provides specific, single-cell measurements in three dimensions across tissues of very different scale.

## DISCUSSION

Iterative RNA imaging in expanded tissue can resolve individual transcripts deep within intact samples, but the images alone do not yield single-cell measurements. Constructing a cell-by-gene expression matrix requires image registration, spot detection and cell segmentation, and errors at any of these steps can be difficult to identify in the final matrix. idFISH addresses this measurement gap by integrating tissue expansion, probe design and image acquisition with these computational steps. Each count in the resulting expression matrix can be traced to a detected spot, a segmented cell and the registered images, enabling visual inspection of the underlying measurements.

We evaluated idFISH in two datasets from *Drosophila* and mouse brain tissue. In the *Drosophila* central brain at 24h APF, a 27-gene experiment tested the complete workflow. Mean expression per gene was highly correlated across five clones from four brains, and the proportions of the three neuronal classes were nearly identical across clones. For the genes imaged, idFISH detected approximately twice as many molecules per cell as droplet-based scRNA-seq. Marker contrast between neuronal classes was comparable to that of scRNA-seq (with ∼100-fold coverage) overall and higher in early-born neurons. In the adult mouse cortex, cells classified using 24 genes occupied their expected cortical layers, and marker specificity was comparable to that observed with MERFISH and snRNA-seq. Approximately three quarters of the captured cells were measured in their entirety. Together, these results support the application of idFISH to both fly and mammalian brain tissue.

We envision idFISH to revolutionize the field by merging omics research with complex biology. It offers multiple advantages over scRNA-seq: no cell loss, minimal gene dropout, no batch effect besides preserved spatial info. It allows high-resolution annotation of cell types/states by hierarchical clustering of informative genes within and across samples, indicating no batch effect. We can then immediately locate the cells of specific types/states in situ. By contrast, it is technically demanding to map and validate the inferred transcriptome types from scRNA-seq to endogenous tissues. Visualizing omics info with single-cell resolution in intact tissues by idFISH promises to finally integrate the omics power into actual biology.

Several limitations remain. The reliability of the final expression matrix depends on the accuracy of each step in the workflow. Repeated volumetric acquisition, nonrigid registration and three-dimensional segmentation also require substantial storage, GPU memory and processing time. The image volumes occupied approximately 400 GB per dataset, and segmenting the mouse section using rotation consensus required 82h on four high-performance GPUs. Applying idFISH to a new organism also requires its parameters and models to be evaluated again.

Further automation, computational optimization and models trained on a broader range of tissues could improve the efficiency and applicability of idFISH. By linking expression measurements to their underlying images, idFISH provides a foundation for reproducible, cell-resolved RNA measurements in intact tissue across species.

## METHODS

### Fly genetics and brain dissection

To label the lAL lineage, we crossed *tub-GAL80ts; rbp6-GAL4* with *dpnEE>KDRT-stop-KDRT>Cre::PEST; act>LoxP-stop-LoxP>LexA::P65, lexAop-myr::GFP; UAS-KD*, as previously described [33,34]. Larvae that hatched within a 2-h window were heat-shocked at 37 °C for 1 hour to induce labeling of the lAL lineage, and were then reared on standard J food at 25 °C until pupation. Brains at 24 h after puparium formation (APF) were prepared following the EASI-FISH protocol with several modifications [8,9]. Brains were dissected in freshly prepared adult hemolymph saline (AHS) and fixed in 2 ml of 4% PFA in AHS in a protein low-bind Eppendorf tube for 40 min on a nutator at room temperature (RT). For permeabilization, brains were washed four times with 2 ml of PBT (0.5%) for 15 min each on a nutator. They were then incubated for 1 h in blocking solution containing 50 µM dNTPs, to block non-specific binding of oligo-conjugated antibodies in the tissue.

### Antibody–oligo conjugation and antibody staining

Proteins were detected with antibodies conjugated to an oligo carrying a unique docking sequence, which was later hybridized to a 5′ Acrydite™-modified gel-anchoring oligo, using a protocol modified from a previous study [35]. For GFP labeling, the docking oligo (5′-GGCATCAACATAGCACTCAC-3′) was purchased from AlphaThera and crosslinked to the anti-GFP antibody (Invitrogen, A11122) under UV light for 2 h according to the manufacturer’s instructions. The oligo-conjugated antibody was diluted in blocking solution and incubated with the brains overnight at 4 °C. After four washes with PBT (0.5%), brains were post-fixed in 4% PFA in PBS for 10 min and washed four times with PBT (0.5%) for 15 min each. Brains were then serially dehydrated on ice in 2 ml of ice-cold PBT:70% EtOH at ratios of 3:1, 1:1 and 1:3 for 15 min each, rinsed twice with 2 ml of ice-cold 70% EtOH, and stored in 70% EtOH at 4 °C for at least overnight. Brains can be stored in 70% EtOH at 4 °C for up to 6 months.

### Assembly of the 5′ Acrydite™ gel-anchoring oligo

Brains were serially rehydrated on ice in 2 ml of ice-cold PBT (0.1%):70% EtOH at ratios of 1:3, 1:1 and 3:1 for 15 min each, and then washed twice with PBT (0.1%) for 15 min each. Brains were pre-incubated in 200 µl of 10% EC buffer for 30 min at 37 °C. An additional 200 µl of 10% EC buffer containing 400 nM 5′ Acrydite™-modified gel-anchoring oligo (5′-GTGAGTGCTATGTTGATGCCGAGAGCCTCAACCTACCTCCAACTCTC-ACCATATTCGCTTC-3′), 400 µM dNTPs and 0.4% PVSA was then added, and the brains were incubated for 4 h at 37 °C. Brains were washed three times with 10% formamide in 5× SSCT for 15 min each at 37 °C, followed by three washes with 5× SSCT for 15 min each at RT.

### Gel embedding and expansion

After assembly of the anchoring oligo, brains were equilibrated in 1× PBS for 30 min and then incubated in 0.1 mg/ml Acryloyl-X SE (AcX, Invitrogen™, A20770) for 3 h at RT on an orbital shaker at 400 rpm. During this incubation, the gel chamber was prepared. A 75 × 50 mm non-charged slide (Corning™, 294775X50) was wiped with RNase decontamination reagent, rinsed several times with ddH2O and air-dried. A silicone gasket (100 µm thick, cut to the desired shape; Bioptechs) was adhered to the slide, and the chamber surface was coated with 20 µl of poly-L-lysine (Ted Pella, 18026) and air-dried at 37 °C; the coating was repeated once. To mount the brains, 150 µl of 1× PBS was added to the chamber. The AcX-treated brains were rinsed with 1× PBS, transferred to the chamber with fine tweezers and gently pressed onto the center of the chamber surface. Before gelation, the brains were equilibrated with gel solution: the PBS was carefully removed and 150 µl of freshly prepared, ice-cold TREx-1000 gel solution was added for 10 min at 4 °C, and this step was repeated once. A final 40 µl of gel solution was then added, and a Gel Slick-coated coverslip was gently placed over the chamber, avoiding air bubbles. The coverslip was pressed down to seal the chamber, and the sample was incubated at 4 °C for 10 min and then polymerized at 37 °C for 1.5 h. The brain-containing gel was detached from the coverslip, cut into smaller pieces and digested in Proteinase K digestion buffer overnight at 37 °C.

### Coverslip silanization and gel anchoring

To expand the gel, it was washed three times in 5× SSCT and three times in TE buffer, for 30 min each. The expanded gel was then incubated in re-embedding polyacrylamide (PA) solution for 30 min on ice. To bind the hydrogel covalently to a 40-mm coverslip, the coverslip was silanized as described (), and a silicone gasket (200 µm thick, cut to the desired shape; Bioptechs) was adhered to it. The expanded gel was placed at the center of the chamber, and enough PA solution was added for a Gel Slick-coated coverslip to seal the chamber. The gel was polymerized for 1.5 h at 37 °C. After re-embedding, the sample was assembled into an FCS4 chamber (Bioptechs) and connected to an Aria automated microfluidic perfusion system (Fluigent) for idFISH.

### Fluidics setup

The Aria system can deliver up to 10 solutions. In our setup, one reservoir held the primary probe mixture, one the H1 hairpin mix and one the H2 hairpin mix. Six further reservoirs held 5× SSCT, 30% formamide wash buffer, 75% formamide stripping buffer, HCR amplification buffer, DAPI staining buffer and imaging buffer. Each round of idFISH consisted of the following steps: (1) wash with 5× SSCT for 10 min; (2) pre-hybridization with HCR amplification buffer for 10 min; (3) primary probe incubation for 10–12 h; (4) wash with 30% formamide wash buffer for 30 min; (5) wash with 5× SSCT for 10 min; (6) pre-incubation with HCR amplification buffer for 10 min; (7) hairpin injection, in which the H1 and H2 mixes were combined in real time by alternating the flow between them, followed by incubation for 3 h; (8) wash with 5× SSCT for 10 min; (9) DAPI staining for 25 min; (10) wash with 5× SSCT for 10 min; (11) exchange into imaging buffer and image acquisition; and (12) incubation with 75% formamide stripping buffer to remove the primary probes and HCR hairpins before the next round.

### Probe design and synthesis

Primary probes were either purchased from Molecular Instruments or designed and synthesized in-house as previously described [36]. An open-source HCR probe design tool (https://github.com/jefflee1103/HCRv3_probe_design) was adapted, with modifications to increase probe specificity and to ensure that probes can be removed by formamide stripping. All possible 52-nt probes covering the full length of the mRNA of interest were generated. Candidates were first filtered by thermodynamic properties. The Gibbs free energy change (ΔG) had to be between −25 and −35 kcal/mol, with a difference of less than 4 kcal/mol between the two halves of a pair, and the melting temperature (Tm) had to be between 70 and 80 °C. Candidates containing runs of four or more identical nucleotides were excluded, and a BLAST screen was used to remove probes with off-target matches. Up to 25 non-overlapping candidates distributed along the target sequence were selected. Each selected candidate was then split into two probes, and a flexible connector and one half of the split initiator for the chosen hairpin were attached to each. The oligos were synthesized by Integrated DNA Technologies (IDT) at a normalized 10-nmol scale with standard desalting, in plate format. All oligos for a target were pooled into one tube and aliquoted at a working concentration of 1 µM.

### Image acquisition and preprocessing

*Drosophila* brains at 24 h after puparium formation were imaged at an XY pixel size of 0.23 µm. Sixteen brains on one gel were acquired in a reference round (round 0; DAPI and GFP; 0.3-µm Z spacing) and nine FISH cycles (0.6-µm Z spacing). Each cycle measured three genes in the Cy3, Cy5 and mCherry channels, yielding 27 genes and 432 FISH volumes. The mouse secondary motor cortex section, 34 µm below the surface of a 100-µm-thick slice, was imaged at the same XY sampling and 0.6-µm Z spacing in round 0 and six FISH cycles. Each cycle measured four genes in the Cy3, Cy5, mCherry and FITC channels, yielding 24 genes. Round 0 included DAPI and 28S rRNA for segmentation. *Sv2b*, *Gad1* and *Cplx3* were acquired in both round 0 and cycle 1; only cycle-1 measurements were used for expression analysis. Nikon ND2 files were converted to 16-bit HDF5 volumes using idFISHer 0.4.0. All measurements were mapped to round 0.

### Registration of imaging cycles

Each FISH cycle was aligned to round 0 using DAPI-stained nuclei. DAPI volumes were averaged 2 × 2 in XY and filtered with a three-dimensional Difference of Gaussians. Nuclei were detected as local maxima exceeding 10% of the 99.9th percentile of the filter response, and their centers were refined by parabolic fitting.

Registration comprised coarse, affine and local steps. Coarse rotation and XY translation were estimated by cross-correlating filtered nuclear-density maps with 5-µm bins. Rotations were searched at 2° intervals and refined at 0.25° intervals; Z translation was estimated from mutual nearest-neighbor correspondences. Affine coherent point drift [13] then aligned the nuclear point clouds using an outlier weight of 0.1, a maximum of 100 iterations and a convergence tolerance of 10⁻⁶. Alignments were accepted when at least half of the nuclei in the overlapping region formed mutual nearest-neighbor pairs within 3 µm.

Residual displacements between mutual nearest-neighbor nuclei within 3 µm were fitted with a cubic B-spline field [14] using control-point spacings of 40 µm in XY and 20 µm in Z. Matched nuclei within 3 µm of the first or last plane of either stack were excluded. The field was fitted by least squares with a second-difference penalty and a smoothing factor of 3.0, scaled by the ratio of the mean diagonals of the data and penalty matrices. Pairs with residuals exceeding four robust standard deviations (1.4826 × the median absolute deviation) on any axis were removed before refitting. Nuclei were then rematched within 2 µm and the field fitted again.

Registration accuracy was assessed across 144 brain–cycle pairs using median distances between matched nuclei, residuals of correspondences withheld from local fitting, and GFP image correlation. Nuclear matching used a 3-µm radius, increased to 8 µm before registration. For local validation, 20% of matched pairs were withheld at random, and their root-mean-square residuals were compared with those after affine registration. Final fields used all matched pairs. GFP volumes were resampled at 0.6-µm Z spacing, high-pass filtered by subtracting a Gaussian blur with standard deviations of 2, 12 and 12 voxels in Z, X and Y, and compared by Pearson correlation after excluding XY margins of 100 pixels and Z margins of 10 planes. GFP was not used to estimate the transformations.

### RNA spot detection

RNA spots were detected using RS-FISH 2.4.1 [15], with a difference-of-Gaussians filter σ of 1.3 pixels and anisotropy factors of 0.82 for fly and 0.70 for mouse. Candidate spots were localized by radial-symmetry fitting with RANSAC outlier rejection. Other settings were a support radius of 3 pixels, an inlier ratio of 0.1, a maximum error of 1.5 pixels and no background subtraction. Fly intensities were scaled to the minimum and maximum of each volume; mouse intensities used the fixed range 0–65,535.

Mouse thresholds were selected manually for each gene volume using the interactive RS-FISH plugin in Fiji [37] and checked in crops spanning different cortical depths. The mouse anisotropy factor was estimated from Gaussian fits to 1,092 isolated spots. Mouse detection used XY blocks of 256 × 256 pixels, and spots within 6 pixels in X or Y of zero-valued stitching padding on the same plane were discarded.

### Automated threshold selection for fly data

An elastic-net regression model [16] predicted detection thresholds from 54 manually thresholded volumes in an independent dataset comprising three brains, six cycles and three channels. Predictors comprised five image statistics and channel indicators: the median and 99.99th percentile of the filter response, the latter divided by its robust standard deviation, the 99.99th percentile of image intensity, and the fraction of voxels above an Otsu threshold [38]. The first, second and fourth statistics were log-transformed, and all predictors were standardized before fitting the natural logarithm of the detection threshold.

The five statistics were selected from 40 candidates using all 54 annotated volumes, by fitting elastic-net models to 500 subsamples stratified by brain and channel and retaining features selected in at least 80% of fits. The final model used a regularization strength of 0.001 and an L1 ratio of 0.2. With this predictor set held fixed, performance was assessed by leaving out one brain at a time, with regularization parameters selected within each training set. Accuracy was summarized by R² on log thresholds and median relative error. Threshold sensitivity was examined in one *mid* volume by repeating detection at half and twice the predicted threshold.

### Training of iSegmenter

iSegmenter 0.4.1 was obtained by fine-tuning Cellpose-SAM [17] from the cpsam_v2 weights in Cellpose 4.2.1. Training annotations comprised 222 slices from five clones in four fly brains across two gels: 75 XY, 75 XZ and 72 YZ slices, containing 4,844 manually outlined cell profiles. Six slices served as background training examples. Two augmented copies of each slice were generated, giving 666 training images. Augmentation combined geometric deformation of images and masks with two randomly selected image-only changes in brightness, contrast, channel balance, noise or blur; Cellpose additionally applied its online rotation, flipping and scaling augmentation.

Learning rate, weight decay and batch size were optimized using Optuna [19] and three-fold cross-validation. Each fold withheld the original slices from one of the three brains in the first gel; augmented copies of that brain were excluded from training. Slices from the second gel were used only for training during cross-validation. Models were trained for up to 200 epochs per fold, and trials were ranked by the mean minimum validation loss after five-epoch median filtering. The final model was trained on all 666 images for 101 epochs with a learning rate of 1.3 × 10⁻⁶, weight decay of 2.5 × 10⁻⁷ and batch size of 4.

### Three dimensional segmentation and rotation consensus

Segmentation used round-0 DAPI and GFP for fly clones and DAPI and 28S rRNA for the mouse section. Each channel was scaled to 8 bits using its 99.9th percentile as the upper limit. Mouse volumes were interpolated along Z to isotropic voxels before segmentation, and labels were returned to the original planes by nearest-plane sampling. Cellpose 4.0.8 was run in three-dimensional mode [20], combining flows predicted from XY, XZ and YZ views, with a flow threshold of 1.0, cell-probability threshold of 0 and default diameter, without percentile clipping during normalization.

Rotation consensus combined the original orientation with uniformly sampled three-dimensional rotations generated using a fixed seed. Each random rotation included an axis reflection with probability 0.5. Rotated images were segmented, and labels were transformed back using nearest-neighbor interpolation. Labels from different orientations were linked when their intersection over union (IoU) was at least the linking threshold, and connected groups represented candidate cells. Each voxel was assigned to the cell supported by the largest number of orientations; voxels below the minimum support and cells smaller than 1,000 voxels were removed. The key parameters, including orientations, linking IoU, and minimum support for the fly and mouse data, were chosen by iterating through the entire parameter space and selecting the combinations that yielded the highest similarity to one fly clone at 72h and a section of mouse data acquired at P57, hand-drawn by experts. Fly clones used 40 orientations, a linking IoU of 0.75 and minimum support of 6. Mouse tiles used 20 orientations, a linking IoU of 0.30 and minimum support of 3.

### Segmentation benchmark

Each method was compared with three-dimensional reference masks annotated by an expert: one fly clone at 60 h after larval hatching that was not used for training (71 cells), and one block through the full depth of the mouse section (194 × 59 × 32 µm of tissue), containing 117 reference cells with at least half of their voxels in the block.

iSegmenter was compared with its single pass in the original orientation (iSegmenter without TTA), Cellpose-SAM [17], Cellpose-SAM with u-Segment3D [21], StarDist3D [22] and EmbedSeg3D [23]. Cellpose-SAM was run in three-dimensional mode on the same input as iSegmenter, with the pretrained weights from which the iSegmenter model was fine-tuned. StarDist3D and EmbedSeg3D were applied to the DAPI channel with their published weights, after the image was rescaled to the nucleus size (and, for EmbedSeg3D, the intensity range) of their training data.

Predicted and reference cells were matched one to one at an IoU of at least 0.5, and recall, precision and F1 were computed from the matches; precision and F1 were also computed at IoU thresholds from 0.5 to 0.95 in steps of 0.05. In the fly brain, where only the clone was annotated and outline agreement was the mean IoU of matched cells. In the mouse block, precision included all predictions with at least half of their voxels in the block, and outline agreement was the median IoU of each reference cell with its best-matching prediction (0 if none). Unmatched predictions were classified as splits (two or more objects each at least half inside one reference cell), merges (one object covering at least half of each of two or more reference cells) or extra objects.

### Transcript assignment and fly data analysis

Spot coordinates were transformed into the round-0 frame using the affine transformation and local displacement field. Because the field was defined in reference coordinates, transformed positions were obtained by fixed-point iteration. Each spot was assigned to the cell label at its nearest grid voxel; spots outside all masks were excluded. Gene counts were stored with each cell’s centroid and volume.

Five clones from four fly brains were analyzed. Fly clones were segmented using iSegmenter 0.4.1 with rotation consensus, followed by manual correction in iViewer, removal of labels smaller than 1,000 voxels and morphological closing to fill small gaps. Fly distances and volumes were expressed in expanded-gel units, using voxels of 0.23 × 0.23 × 0.3 µm.

Cells were clustered jointly using class-marker and neurotransmitter genes, correlation distance and average linkage, and the hierarchy was cut into ten clusters. Clusters were assigned to AMMC neurons (*mid*, *acj6* and *Lim3*), lateral projection neurons (*unpg*, *vvl*, *otp* and *mirr*), or local interneurons (*D*, *Dr* and *Ets65A*) from their marker expression. Subsequent comparisons used cells assigned to one of these classes. Total transcript counts were summed across the 27 genes. Spot density was defined as spots per cell-mask volume, and depth as the centroid Z position from the first imaged plane. Their association was measured by Spearman correlation within each clone. Class proportions were calculated within each clone. Gene-level reproducibility was assessed by Pearson correlation of log₁₀ mean counts, comparing each clone with the mean of the other four and comparing all clone pairs. Spatial grouping was measured as the fraction of each cell’s six nearest neighbors within its clone belonging to the same class, with class means compared against 2,000 label permutations within each clone.

For comparison with scRNA-seq, counts of the same 27 genes were summed as spots or unique molecular identifiers per cell. The sequencing dataset contained 18,621 cells in 57 Leiden clusters [39], including 13,963 cells assigned to the three neuronal classes. For idFISH, raw counts were standardized by gene within each clone, and class means were averaged across clones. For scRNA-seq, counts were normalized to 10,000 per cell, log(1 + x)-transformed, standardized by gene across all 18,621 cells and capped at a z-score of 10. Early-born neurons were represented by *Imp*-high idFISH subclusters and sequencing clusters in which *Imp* was detected in at least 90% of cells.

For clustering and class annotation of our fly brain idFISH data at 24 APF, we first removed small-mask outliers identified by a Gaussian mixture model. We also removed neuroblasts, identified as the clone’s largest cell with more than five times the median volume of the other cells. We next standardized raw counts by gene within each clone using z-scores. Cells from all clones were then clustered jointly using 20 class-marker and neurotransmitter genes by hierarchical clustering with cosine distances. The average-linkage hierarchy was cut into ten clusters so that small or mixed groups were not forced into a class. Each cluster was assigned to ganglion mother cells (mid only), AMMC neurons (mid, acj6 and Lim3), lateral projection neurons (unpg, vvl, otp and mirr) or local interneurons (D, Dr and Ets65A), according to the class whose transcription factors it expressed most strongly. Clusters without a dominant class signature were left unassigned. After inspection, six cells that expressed transcription factors of another class but none of their own were reassigned.

### Mouse processing and cell type assignment

The mouse section was segmented with iSegmenter 0.4.1 in a 12 × 5 grid of tiles overlapping by 190 pixels. Channel scaling used the 99.9th percentile of the entire section. Neighboring masks were merged by mutual best IoU matches in their overlapping regions, yielding 7,887 cells. Expression analyses retained the 5,623 cells present in the imaged volumes of all six FISH cycles. Coordinates and volumes were converted to tissue units using expansion factors of 1.75 in XY and 2.5 in Z, giving voxel dimensions of 0.131 × 0.131 × 0.24 µm and a section thickness of 32.4 µm.

Cell types were assigned using an annotated primary motor cortex snRNA-seq reference [28,29] containing 159,738 nuclei. Reference labels comprised nine glutamatergic subclasses, GABAergic cells and non-neuronal cells; L5 IT and L6 IT clusters were reassigned among L4/5 IT, L5 IT and L6 IT using mean marker z-scores. idFISH counts were divided by cell volume, log(1 + x)-transformed and standardized by gene across the 5,623 cells. Reference counts were normalized to 10,000 per nucleus across all genes, log-transformed and standardized by gene. Up to 5,000 nuclei per label were sampled, leaving 44,133 reference nuclei. The datasets were combined using the 24 measured genes, reduced to 23 principal components and integrated with Harmony [30] using dataset as the batch variable. Every idFISH cell received the most frequent label among its 30 nearest reference nuclei in the integrated space.

### Mouse spatial and expression comparisons

Cortical depth was measured as the shortest distance from a cell centroid to the pial boundary traced on the mean DAPI projection. MERFISH cells from Allen Brain Cell Atlas [31] mouse 638850, sections 55 and 56 in both hemispheres (8,404 cells), were mapped to the idFISH frame by fitting hemisphere outlines and evaluated against the same pial trace. Subclass depth order was compared by Spearman correlation of median depths across eight subclasses.

Marker comparisons used 3,818 glutamatergic idFISH cells within 1.46 mm of the pia and with volumes of 100–3,000 µm³, together with corresponding MERFISH cells and reference nuclei. Within each dataset, raw counts were log(1 + x)-transformed and standardized by gene across the selected cells. Mean z-scores were calculated for subclasses containing at least ten cells and averaged across genes within each marker set. Markers were classified as enriched in their designated subclass or depleted from another subclass at mean z-scores above 0.5 or below −0.5, respectively; thresholds of 0 and 1 were also examined. Twenty markers were evaluated, excluding the two L6 IT Car3 markers; nine were measured by MERFISH. *Sv2b* was compared across idFISH, MERFISH and snRNA-seq, and *Gad1* between idFISH and snRNA-seq. Z-scores for these comparisons were recomputed across glutamatergic and GABAergic cells, with the depth and volume filters applied to idFISH cells.

To approximate thinner sections, the volume was divided into three slabs of 42 planes, each approximately 10 µm thick. Cell fragments and their transcripts were retained within each slab, with the same volume filter applied to fragments. A cell was considered complete in depth if its mask touched neither the first nor the last Z plane. For section-thickness analyses, windows from 5 to 32.4 µm were evaluated at 0.5-µm increments and 200 evenly spaced positions per thickness. At each position, the fraction of cells with centroids inside the window whose entire masks were also contained within it was calculated; the median across positions was reported.

#### Software

Analyses used idFISHer 0.4.0, Python 3.11, NumPy [40] 1.26, SciPy [41] 1.16, CuPy [42] 13.6, RS-FISH [15] 2.4.1, Cellpose [17] 4.0.8 for inference, PyTorch [43] 2.8, Cellpose 4.2.1 and Optuna [19] 4.9.0 for model training, scikit-learn [44], harmonypy [30] 2.1.0 and iViewer.

## ACKNOWLEDGEMENTS

We thank Holly Crawford for technical support on mouse brain sections. We thank undergraduate assistants Jerry Zhu for software development support and Shivayne Gandotra for manual checking of computational output.

## AUTHOR CONTRIBUTIONS

**J.L.:** 3D image processing pipeline (lead); idFISH data analysis (lead); Writing – original draft (lead).

**C.-P.Y.:** idFISH (lead); Fly idFISH data production (co-lead); scRNA-seq (lead); Writing – original draft (key contributor)

**H.-M.C.:** idFISH (key contributor); 3D image processing pipeline (contributor); Fly idFISH data production (co-lead); Fly idFISH data analysis (key contributor); scRNA-seq (key contributor)

**R.A.A.:** Mouse idFISH data production (lead); Mouse idFISH data analysis (key contributor); Writing – original draft (contributor)

**C.T.:** idFISH (key contributor); scRNA-seq (key contributor)

**S.Z.:** Fly idFISH data analysis (key contributor)

**J.-C.K.:** 3D image processing pipeline (contributor); scRNA-seq (contributor)

**J.S.:** 3D image processing pipeline (contributor)

**T.S.:** 3D image processing pipeline (supervisor); Writing – original draft (contributor)

**T.L.:** Conceptualization (lead); Fly idFISH data analysis (contributor); Writing – original draft (key contributor)

## SUPPLEMENTARY FIGURES

**Supplementary Figure 1.**
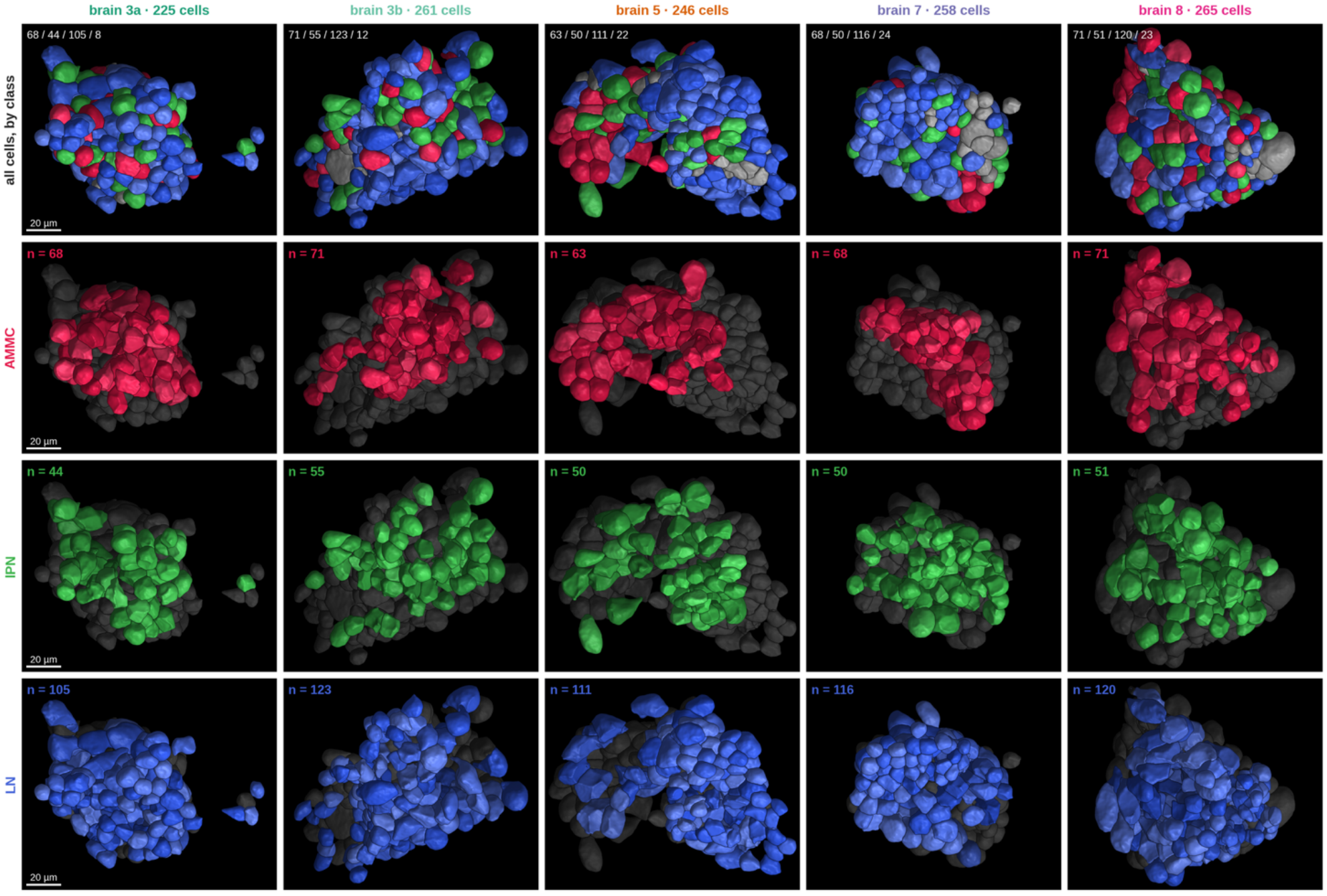
Neurons of the same class are spatially grouped within each clone. 3D masks of the cells of the five lAL clones (columns), viewed as in Fig. 4a. Top row, all cells colored by class: AMMC neurons (red), lPNs (green), LNs (blue) and cells not assigned to these classes (gray); numbers, AMMC / lPN / LN / other cells. Rows 2–4, one class at a time (n, cells), drawn over a dim gray render of the whole clone. Within each clone, the fraction of each cell’s six nearest neighbors that belonged to its own class was 0.44–0.70 for AMMC neurons (0.25–0.30 with class labels permuted 2,000 times within the clone), 0.51–0.64 for LNs (0.45–0.47) and 0.16–0.32 for lPNs (0.19–0.21). Scale bars, 20 µm.

**Supplementary Figure 2.**
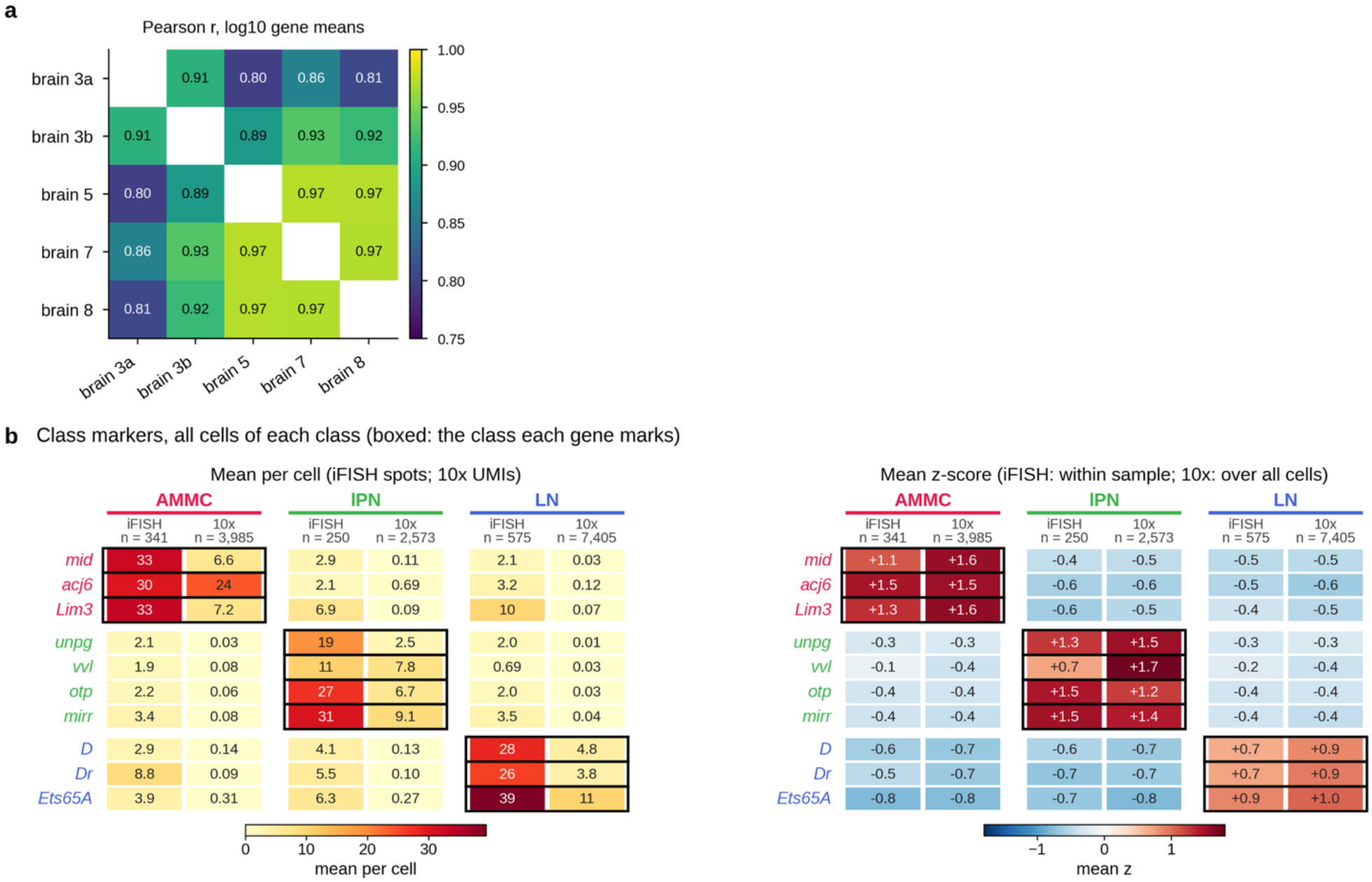
Gene-level reproducibility across clones and class-marker expression in all cells. **a**, Pearson correlation of log10 mean spots per cell over the 27 genes between each pair of clones. **b**, Class markers in all cells of each class, rather than only the *Imp*-high cells of Fig. 4e: mean count per cell (left; idFISH spots, scRNA-seq unique molecular identifiers) and mean z-score (right; idFISH within each clone, scRNA-seq over all sequenced cells). Boxes, the class each gene marks; n, cells per class and platform.

**Supplementary Figure 3.**
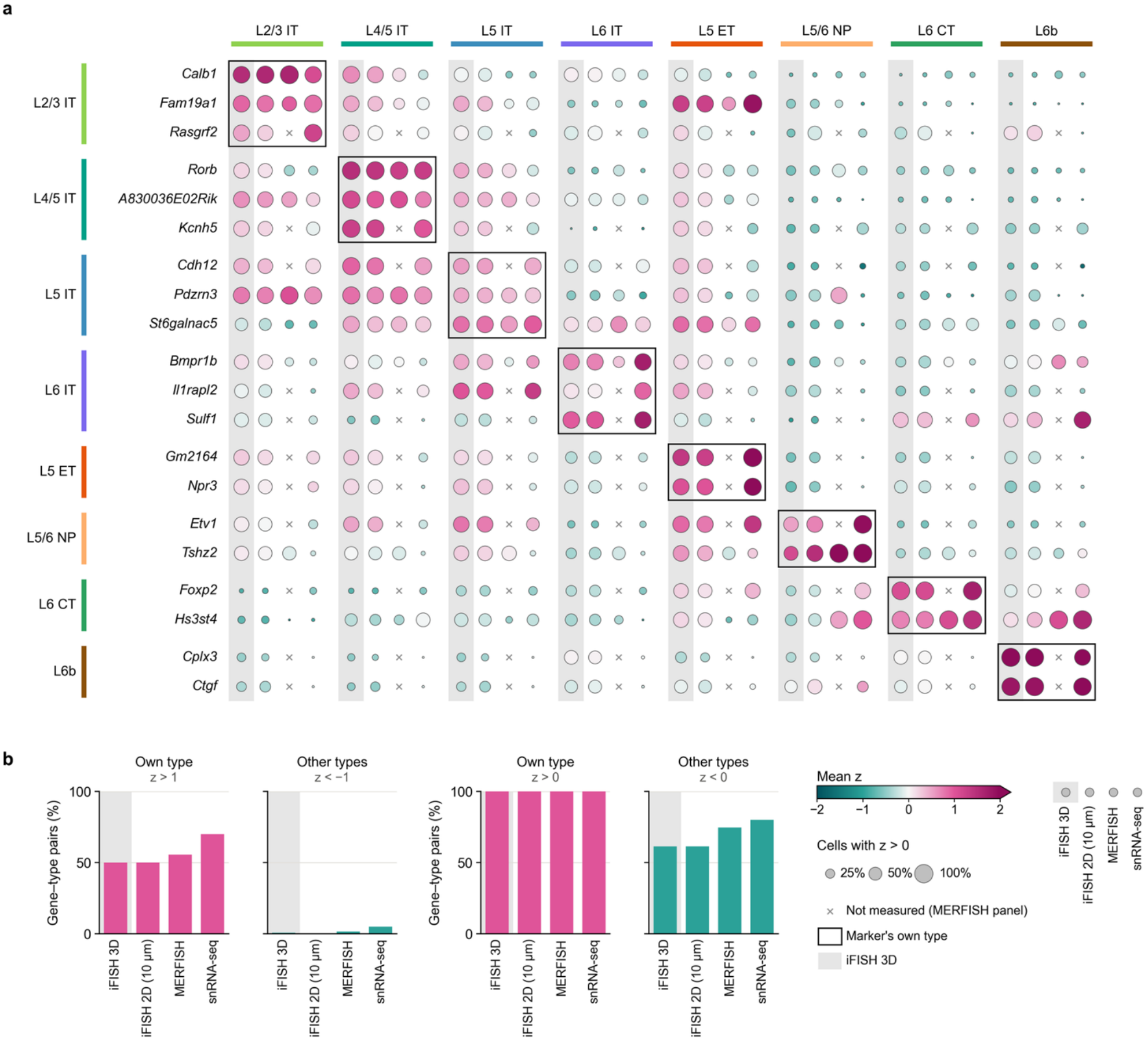
Layer markers gene by gene, and marker specificity at other thresholds. **a**, The dot plot of Fig. 5g with one row per gene: the 20 layer markers, grouped by the subclass they mark, in each subclass, for idFISH 3D, idFISH 2D (10-µm slabs), MERFISH and snRNA-seq. Color, mean z-score; size, percentage of cells with z > 0; black boxes, the gene’s own subclass; ×, gene not on the MERFISH panel (11 of 20). **b**, The comparison of Fig. 5h at a strict threshold (z > 1 in the own subclass and z < −1 in the others; left) and a lenient one (z > 0 and z < 0; right). Datasets, cells and z-scores as in Fig. 5g.

## BUFFER RECIPES

### Antibody blocking buffer

| Working concentration | Volume from stock | Stock concentration |
|---|---|---|
| 3% BSA | 600ul | 50mg/ml Pure BSA (Invitrogen™, AM2616) |
| 1X PBS | 100ul | 10x PBS (Invitrogen™, AM9625) |
| 0.5% triton X100 | 50ul | 10% Triton X100 (Sigma, T8787) |
| ddH2O | 240ul | CellPro™ nuclease-free water |
| RNase inhibitor | 2.5ul | NEB, M0314 |
| dNTP | 0.5ul | 100mM dNTP (Thermo Scientific™, R1121) |
| **10% EC buffer for oYo anchor:** |  |  |
| Working concentration | Volume from stock | Stock concentration |
| 10% EC | 5ml | Ethylene carbonate (Sigma, E26258) |
| 2X SSC | 5ml | 20xSSC(Invitrogen™, AM9765) |
| 0.1% tween | 250ul | 20% Tween 20 (Sigma, P1379) |
| 10% dextran sulfate | 10ml | 50% dextran sulfate (Sigma, S4030) |
| ddH20 | 30ml | CellPro™ nuclease-free water |
| For 1ml anchor working |  |  |
| 400pmole Anchoring oligo | 4ul | 100uM stock |
| 1000x dNTP | 4ul | 100mM dNTP (Thermo Scientific™, R1121) |
| 3.8mg/ml PVSA | 10ul | 40% PVSA (Sigma, 278424) |
| **TREx-1000 Gel:** |  |  |
| Working concentration | Volume from stock | Stock concentration |
| 14.284% acrylamide | 28.568ml | 40% acrylamide (Bio-RAD, #1610140) |
| 1% sodium acrylate | 20ml | 4M Na acrylate (acrylic acid, Sigma, 147230) |
| 0.1% bis solution | 4ml | 2% bis solution (BIO-RAD, #1610142) |
| 1x PBS | 8ml | 10x PBS (Invitrogen™, AM9625) |
| ddH2O | 14.632ml | CellPro™ nuclease-free water |
| Premix | 940ul |  |
| 0.01% 4-HT | 20ul | 0.5% 4-Hydroy-TEMPO (Sigma, 176141) |
| 0.2% TEMED | 20ul | 10% TEMED (Sigma, T22500) |
| 0.2% APS | 20ul | 10% APS (Sigma, A3678) |
| **PA Gel:** |  |  |
| Working concentration | Volume from stock | Stock concentration |
| 4% acrylamide:0.2%bis | 400ul | 40% acrylamide/bis solution (19:1) (BIO-RAD, #1610144) |
| 4X SSC | 800ul | 20xSSC(Invitrogen™, AM9765) |
| 0.01% 4-HT | 40ul | 0.5% 4-Hydroy-TEMPO (Sigma, 176141) |
| 0.2% TEMED | 40ul | 10% TEMED (Sigma, T22500) |
| 0.2% APS | 40ul | 10% APS (Sigma, A3678) |
| ddH2O | 2.7ml | CellPro™ nuclease-free water |
| **Proteinase K digestion buffer:** |  |  |
| Working concentration | Volume from stock | Stock concentration |
| 50mM Tris-HCl 2.5ml | 2ml | 1M Tris-HCl, pH8.0 (Invitrogen™, 15568025) |
| 1mM EDTA | 0.08ml | 0.5M EDTA (Invitrogen™, AM9260G) |
| 5xSSC | 10ml | 20xSSC(Invitrogen™, AM9765) |
| 0.1% Triton-X100 | 0.4ml | 10% Triton X100 (Sigma, T8787) |
| ddH2O | 23.5ml | CellPro™ nuclease-free water |
| Make 2ml working ProK |  |  |
| premixed | 1.8ml |  |
| 1% SDS | 0.2ml | 10%SDS (Invitrogen™, AM9823) |
| Proteinase K | 40ul | Proteinase K (Invitrogen™, 25530049) |
| **5x SSCT:** |  |  |
| Working concentration | Volume from stock | Stock concentration |
| 5x SSC | 25ml | 20xSSC(Invitrogen™, AM9765) |
| 0.1% Tween 20 | 0.5ml | 20% Tween 20 (Sigma, P1379) |
| ddH2O | 73.5ml | CellPro™ nuclease-free water |
| **30% Hyb Buffer (aliquot and store at -20):** |  |  |
| Working concentration | Volume from stock | Stock concentration |
| 5x SSC | 125ml | 20xSSC(Invitrogen™, AM9765) |
| 10% dextran sulfate | 100ml | 50% dextran sulfate (Sigma, S4030) |
| 30% formamide | 150ml | Formamide (deionized) (Invitrogen™, AM9342) |
| 0.1% Tween 20 | 2.5ml | 20% Tween 20 (Sigma, P1379) |
| ddH2O | 125ml | CellPro™ nuclease-free water |
| **75% stripping Buffer (aliquot and store at -20):** |  |  |
| Working concentration | Volume from stock | Stock concentration |
| 5x SSC | 125ml | 20xSSC(Invitrogen™, AM9765) |
| 75% formamide | 375ml | Formamide (deionized) (Invitrogen™, AM9342) |
| 0.1% Tween 20 | 2.5ml | 20% Tween 20 (Sigma, P1379) |
| **30% wash Buffer:** |  |  |
| Working concentration | Volume from stock | Stock concentration |
| 5x SSCT | 4.5ml | 5xSSCT |
| 30% formamide | 3ml | 75% stripping Buffer |
| **Amp Buffer:** |  |  |
| Working concentration | Volume from stock | Stock concentration |
| 5x SSC | 25ml | 20xSSC(Invitrogen™, AM9765) |
| 10% dextran sulfate | 20ml | 50% dextran sulfate (Sigma, S4030) |
| 0.1% Tween 20 | 0.5ml | 20% Tween 20 (Sigma, P1379) |
| ddH2O | 55ml | CellPro™ nuclease-free water |
| **Image Buffer:** |  |  |
| Working concentration | Volume from stock | Stock concentration |
| 50mM Tris-HCl 2.5ml | 2.5ml | 1M Tris-HCl, pH8.0 (Invitrogen™, 15568025) |
| 5x SSC | 10ml | 20xSSC(Invitrogen™, AM9765) |
| 0.8% glucose | 4ml | 8% glucose (Sigma, G8270) |
| ddH2O | 22.5ml | CellPro™ nuclease-free water |
|  |  | For 40ml |
| 3ml of image buffer |  |  |
| 2mM Trolox | 60ul | 25mg/ml stock in EtOH(Sigma, 648471) |
| 1mg/ml Glucose Oxidase | 12ul | 50KU dissolved in 2ml ddH2P (Sigma, G2133) |
| 900U catalase | 30ul | 30,000U/ml Catalase (MP Biomedicals™, ICN10042910) |

